# Response times reveal dissociable deficits across perceptual decision-making and metacognition in individuals with hallucinations

**DOI:** 10.64898/2026.12.18.775326

**Authors:** Jay Gandhi, Samuel D. McDougle, Albert R. Powers

**Author notes:** These authors jointly supervised this work (Samuel D. McDougle, Albert R. Powers).

## Abstract

Understanding hallucinations requires considering not only how sensory evidence shapes perception, but also how confidence in one’s perceptual experiences informs beliefs about the presence of stimuli. A prominent account of psychosis holds that confidence-level alterations largely are epiphenomena of aberrant sensory processing: across many paradigms, confidence ratings discriminate correct from incorrect decisions as well as individuals’ own accuracies allow, even if perceptual performance is itself degraded. Accuracy, however, only captures whether sensory evidence was sufficient to support a perceptual decision, whereas response times provide complementary information about the strength of evidence accumulated in reaching that decision. Since evidence accumulation dynamics are systematically altered in psychosis, response times may reveal metacognitive differences obscured by conventional accuracy-normalized measures. Here, participants with (AH+, n=470) and without (AH−, n=190) auditory hallucinations completed a tone-detection paradigm that systematically manipulated stimulus intensities and perceptual expectations. Although confidence tracked perceptual accuracy comparably in both groups (meta-d’:d’), AH+ participants exhibited a systematic dissociation between confidence ratings and the response times. A two-stage computational model revealed seemingly paradoxical alterations across perception and metacognition: during perceptual decision-making, AH+ participants exhibited attenuated sensory evidence accumulation, with a relative increase in the influence of prior expectations. At the confidence stage, the weights assigned to decision evidence and prior expectations were both amplified, with no apparent shift in their relative weighting. Exploratory analyses linked these alterations to distinct positive symptom patterns. These findings indicate that perception and metacognition may make separable contributions to the phenomenology of hallucinations.

## Introduction

Hallucinations are not just percepts in the absence of corresponding stimuli; they are false percepts believed to be true^1,2^. The ability to evaluate the reliability of one’s perceptual experiences––a form of metacognition–– underlies our capacity to distinguish clear percepts from uncertain ones, to arbitrate among competing interpretations, and to determine when to seek additional evidence^3,4^. Understanding hallucinations therefore requires examining not only how sensory evidence shapes perception, but also how subjective confidence is built from underlying perceptual signals.

Early in processing, perception and confidence are grounded in a common stream of information: neural populations that accumulate evidence for perceptual decisions also carry information that underlies confidence in those decisions^5–8^. As information propagates to higher-level regions, however, representations of perception and confidence can begin to diverge^9–15^. Perceptual decisions and confidence ratings are differentially shaped by affect^16,17^, the relative timing of evidence accumulation^18–25^, and prior expectations^26–29^. Such observations motivate two-stage cognitive accounts that distinguish first-order perception from the second-order computations that shape confidence in those percepts^10,30,31^.

Psychotic illness poses a puzzle for this framework. During perceptual decision-making, individuals with psychosis exhibit reduced sensitivity to sensory evidence^32–34^ and a greater relative influence of prior expectations^33,35–39^. They also exhibit alterations in perceptual confidence. Interpreting confidence alterations is difficult, however, because it requires disentangling genuine changes in metacognition from shifts in confidence attributable to upstream perceptual alterations. The field has thus developed analytic approaches that normalize metacognitive performance against individual differences in perceptual accuracy, such as the meta-d’/d’ ratio^31,40^. Within this framework, perceptual sensitivity (d’) quantifies how well choices discriminate stimulus states, metacognitive sensitivity (meta-d’) quantifies how well confidence ratings discriminate correct from incorrect choices, and their ratio or *metacognitive efficiency* (meta-d’:d’) provides a bias-free index of how well an individual’s confidence tracks their own accuracy. Metacognitive efficiency has been found to be intact across many paradigms in psychosis^31,36,40–42^, leading to the view that confidence differences in psychosis largely reflect impairments in the underlying perceptual process, rather than distinct alterations in metacognition^43^.

Yet, the meta-d’:d’ ratio leaves out two aspects of confidence formation. First, it is insensitive to the range and scale that confidence ratings occupy^30,31^: two individuals whose confidence tracks their accuracy equally well may differ in how confident they are across the board. Elevated confidence––particularly in erroneous judgments––has repeatedly been linked to psychosis^44–46^, though it is unclear whether this alteration originates in perception or metacognition. Second, accuracy alone is an incomplete measure of the perceptual decision making process. Consider two decisions that are both correct: one may be reached rapidly, because the sensory evidence strongly favors the chosen response, whereas another may require prolonged evidence accumulation because the evidence is weak or conflicting. While accuracy treats these outcomes as identical, response times suggest that they warrant different levels of confidence^18,19,23,47^. Moreover, meta-d’:d’ can vary with response caution alone^18^, suggesting that it is sensitive to properties of the decision process beyond the confidence-accuracy relationship. Since evidence accumulation dynamics are themselves altered in psychosis^34,48,49^, preserved metacognitive efficiency could mask deficits in how confidence reflects the evidence supporting individual decisions.

It is also unclear how evidence and prior expectations are carried from perception into confidence in psychosis. Does expectation-overweighting shape confidence ratings only indirectly through its effects on perceptual decisions, or does it also modulate confidence directly? And if the influence of evidence versus expectations differs, are these alterations better understood in terms of the *absolute* weight assigned to each information source, or their *relative* weighting, as often formalized in contemporary Bayesian accounts? Addressing these questions requires modeling perceptual decision-making and confidence within a unified framework, so that the influence of expectations can be traced across successive stages of processing.

In the present study, a large sample of individuals with and without auditory hallucinations completed a tone-detection paradigm that systematically manipulated sensory evidence across trials and perceptual expectations across blocks. We first examined how response times and confidence ratings systematically shift across levels of sensory evidence. We then linked choices, response times, and confidence ratings in a two-stage model: a drift diffusion model describing the evidence accumulation underlying choices and response times, and a second-stage model linking decision-specific evidence from the drift diffusion model to confidence ratings. Exploratory correlations examined how these computational alterations vary across hallucination and delusion symptom dimensions. These analyses reveal previously unrecognized changes across perception and confidence formation in individuals with hallucinations.

## Results

### Hallucinations are associated with reduced stimulus sensitivity across choices, response times, and confidence

Participants detected a 1kHz tone embedded in white noise (**Figure 1A**). The tone was either omitted (0 dB) or presented at an individually calibrated intensity corresponding to the participant’s own 25%, 50%, or 75% detection threshold (I_25_, I_50_, I_75_; **Figure 1B**). These intensities were estimated before the main task using two interleaved 40-trial Bayesian staircases (QUEST+ procedure^50^). Participants reported whether they heard a tone (binary choice), and held the response key down to indicate confidence on a five-step scale (“Unsure” to “Certain”). Each trial therefore yielded a choice, response time, and confidence rating (**Figure 1A**).

**Figure 1:**
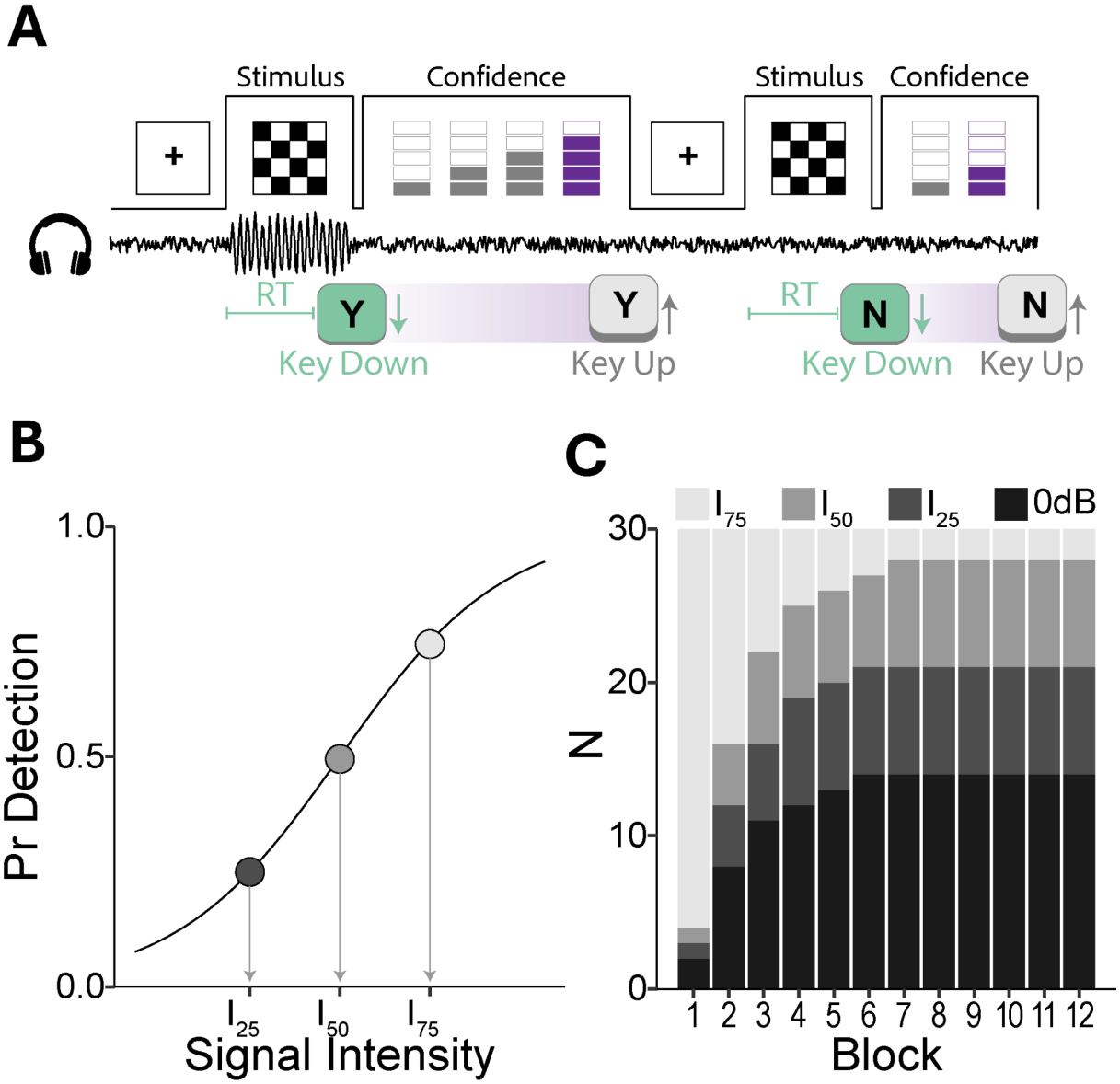
Conditioned Hallucinations Task Design. **A.** Trial Structure. A visual stimulus cued the onset of an auditory tone (1kHz, 1000 ms) embedded in white noise. The tone was presented at varying intensities and occasionally omitted. On each trial, participants reported whether they heard the tone by binary button press. They also indicated their confidence in each decision by holding the button as a confidence bar filled through 5 levels. Each trial thus yielded a choice, response time, and confidence rating. **B.** Individual Stimulus Calibration. Before the main task, two 40-trial adaptive staircases (QUEST) estimated each participant’s psychometric function, from which we derived the intensities at which they would detect the tone 25%, 50% and 75% of the time (I_25_, I_50_ and I_75_). Stimuli were drawn from this individualized stimulus intensity set (when not omitted) during the main task. **C.** Block Structure. Expectations were manipulated across twelve 30-trial blocks by varying the distribution of intensities. Early blocks were enriched with threshold-level tones; later blocks contained more weak and absent tones, altering the tone base-rate (i.e prior) across the task.

Perceptual expectations were manipulated across twelve 30-trial blocks by systematically varying the intensity distribution: early blocks were rich in threshold-level tones, whereas later blocks were rich in weak and absent tones (**Figure 1C**). Participants were stratified by the presence (AH+, n=470) or absence (AH-, n=190) of auditory hallucinations using the Chicago Hallucination Assessment Tool (CHAT^51^), and also completed the Peters et al. Delusions Inventory (PDI^52^). See **Methods** for additional details on the task, clinical assessment, and exclusion criteria, as well as **Table S1** for sample characteristics.

During the main task, AH+ participants showed a reduced effect of stimulus intensity on choice behavior (mixed effects: intensity × AH+: β = −1.23, p < .0001; **Figure 2A**). Because these stimuli were matched by detection rate during our thresholding procedure, differences in detection rates during the main task are conventionally interpreted with respect to task structure rather than perceptual acuity^32,36,53^. On detection trials, response times and confidence ratings for the AH+ group showed a similar flattening across stimulus intensities (RT: β = 0.12, p = .0001; Confidence: β = –0.56, p = .0002; **Figure 2B-C**). Baseline confidence ratings were higher in AH+ participants (AH+: β = 0.33, p < .0001). AH+ participants were not only more likely to report tones on 0dB trials (OR = 1.80, 95% CI [1.46, 2.23], p < .0001), but also more confident in these false detections (Δ_AH+–AH-_ = 0.47, W = 33,156, p < .0001).

**Figure 2:**
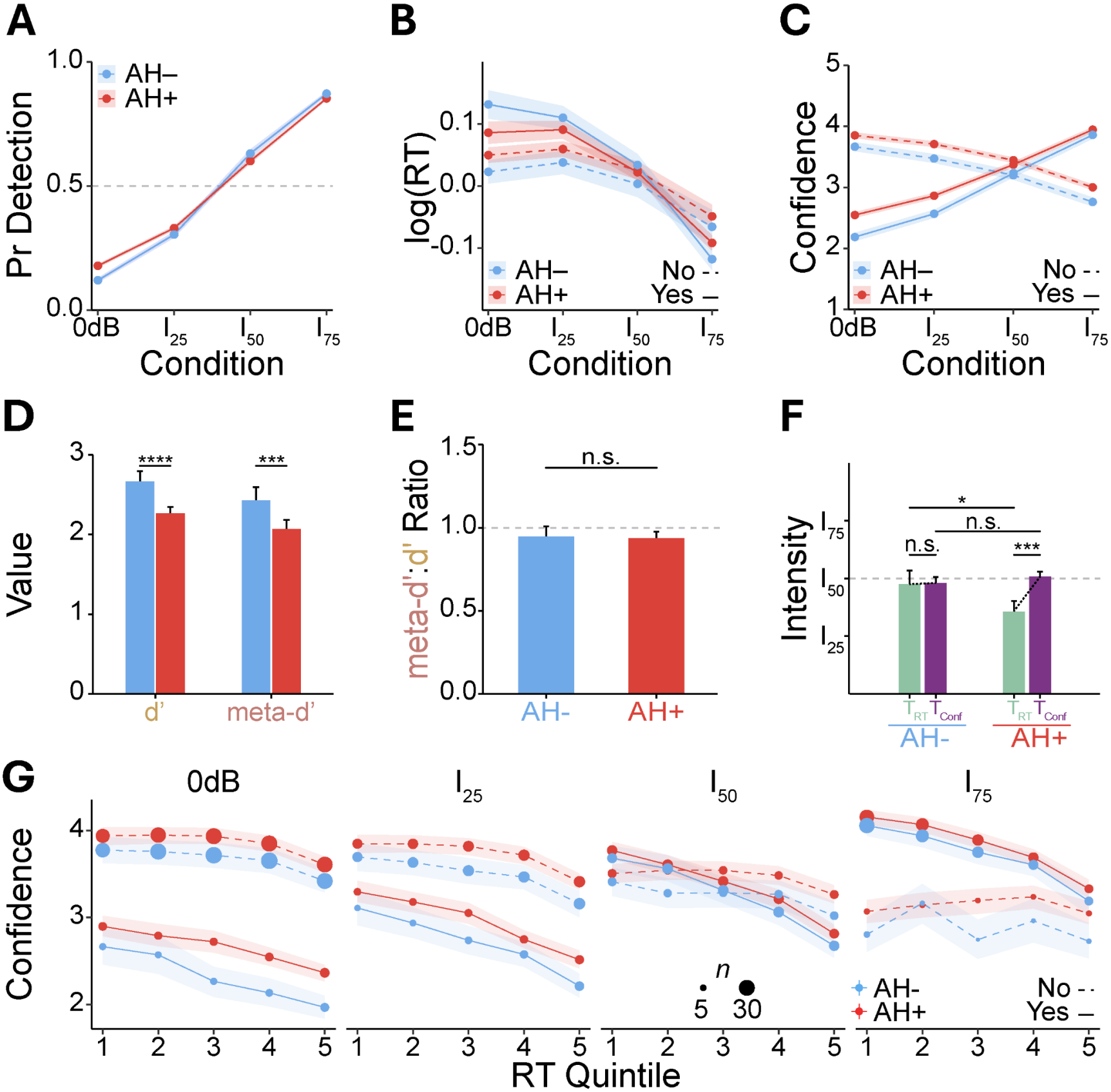
Metacognitive Efficiency is preserved in AH+ participants, but response times and confidence dissociate. **A.** AH+ participants exhibited a reduced effect of stimulus intensity on detection responses and more erroneous detections on 0dB trials. **B.** Response times were less sensitive to stimulus intensity for detection responses in AH+ participants. **C.** Likewise, confidence ratings scaled less steeply with stimulus intensity for detection responses in AH+ participants. Erroneous detections on 0dB trials were more confident in AH+ participants. **D.** Perceptual sensitivity (d’) and metacognitive sensitivity (meta-d’) were attenuated in AH+ participants. **E.** Controlling for individual differences in perceptual accuracy via d’, metacognitive efficiency (meta-d’:d’ ratio) was preserved in AH+ participants, consistent with prior work. **F.** The choice-calibrated intensity levels above which “yes” responses became faster (green) and more confident (purple) differed in AH+, but not AH-, participants. This dissociation was driven by a selective reduction in the RT threshold. The dashed line marks I_50_, the threshold predicted by perfect alignment of response times and confidence ratings with perceptual choices. **G.** Confidence ratings varied systematically with response times after controlling for stimulus intensity and the observed choice, with an omnibus confidence elevation in AH+ participants. All figures show means ± 95% bootstrap confidence intervals, except Figure 2F, which estimates 95% confidence intervals using the delta method. * p < .05, ** p < .01, *** p < .001, **** p < .0001.

### Metacognitive efficiency appears preserved when confidence is normalized to perceptual accuracy

The field-standard metric for metacognitive efficiency, meta-d’:d’, measures how effectively confidence judgments discriminate between correct and incorrect decisions, meta-d’, relative to participants’ own perceptual sensitivity, d’. Consistent with prior work^36,41,43^, AH+ participants exhibited reductions in perceptual sensitivity (d’, Wilcoxon Rank-Sum: W = 56,564, p < .0001; **Figure 2D**) and metacognitive sensitivity (meta-d’, W = 52,768, p = .0003; **Figure 2D**), but not metacognitive efficiency (meta-d’:d’ ratio, W = 45,122, p = .832; **Figure 2E**). By this measure, confidence ratings were thus as sensitive to decision accuracy as perceptual performance allowed. Because the meta-d’:d’ approach requires binary stimulus conditions with above-chance stimulus detection, this analysis was restricted to tone-absent vs. maximum intensity (I_75_) trials. We obtained consistent results treating I_25_ or I_50_ as the signal-present condition (**Figure S1**).

### Hallucinations are associated with a decoupling between response times and confidence ratings

Our goal was to examine whether confidence tracks perceptual decisions when choices and response times are considered jointly. For each participant, we modeled the threshold intensity above which “yes” responses became consistently faster than corresponding “no” responses (RT Threshold), and the threshold intensity above which “yes” responses became more confident than corresponding “no” responses (Confidence Threshold). These thresholds provide complementary estimates of the stimulus strength required to shift perceptual decisions toward detection, a psychometric property directly relevant to hallucination phenomenology. Perfect alignment between choices and confidence would predict that both thresholds fall at I_50_. The model included random slopes and intercepts for block nested within subject to account for subject- and block-level variation.

Bonferroni-corrected Wald z-tests revealed that RT and confidence thresholds did not differ significantly in controls (Δ_RT-Conf_ = –0.005, z = –0.15, p_corr_ > .99) but diverged in AH+ participants (Δ_RT-Conf_ = –0.15, z = –5.63, p_corr_ < .0001; **Figure 2F**). This divergence reflected a selective reduction in RT thresholds, which fell below the 0.5 benchmark (AH+: Δ_RT-0.5_ = –0.15, z = –6.05, p_corr_ < .0001) and below those of controls (Δ_AH+-AH-_ = –0.12, z = –3.08, p_corr_ = .017). Confidence thresholds did not differ from 0.5 in either group (AH–: Δ_Conf-0.5_ = –0.023, z = –1.62, p_corr_ = .837; AH+: Δ_Conf-0.5_ = 0.005, z = 0.39, p_corr_ > .99) or between groups (Δ_AH+-AH-_ = 0.028, z = 1.51, p_corr_ > .99). Confidence ratings may thus appear misaligned with perceptual-decision making specifically when evaluated with respect to response times rather than choices.

Because crossover thresholds identify a single transition point rather than the strength of the relationship between behavioral measures, we also examined how confidence ratings varied as a function of response time (**Figure 2G**). Confidence sensibly decreased with response time after accounting for response category and stimulus intensity (RT: β = –0.71, p < .0001) for all participants, but this relationship was attenuated in AH+ participants (RT × AH+: β = 0.11, p = .033).

### Evidence accumulation is dampened in AH+ participants

The results above underscore the utility of accounting for response times alongside choices, but they leave open how confidence is built from underlying signals. We thus used drift diffusion modeling to account for the evidence accumulation jointly underlying choices and response times^54,55^ and to derive a normative estimate of the internal evidence underlying confidence judgments (**Figure 3A**).

**Figure 3:**
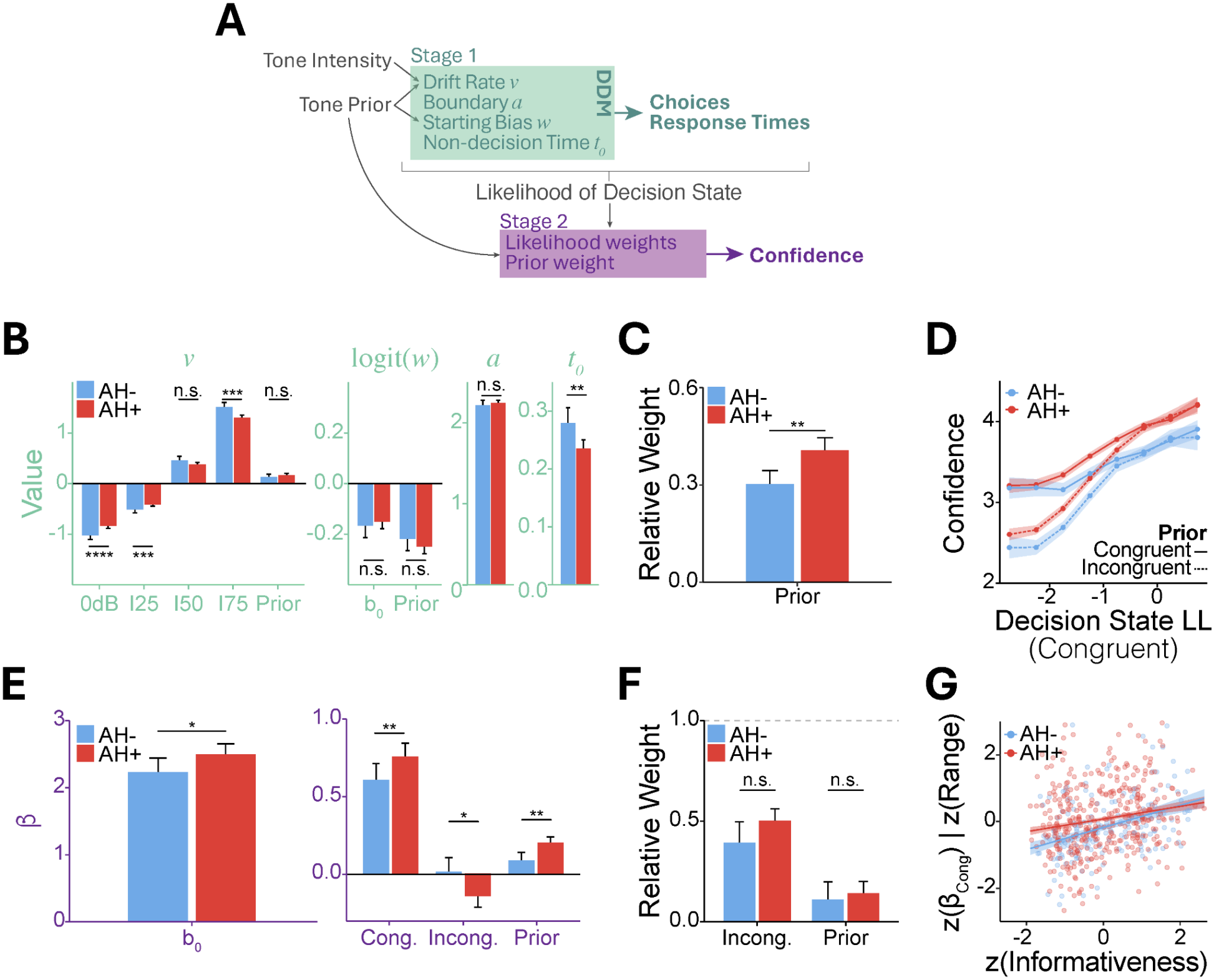
A two-stage model locates distinct alterations in perception and metacognition. **A.** Model Schematic. First stage: A drift diffusion model characterizes the dynamic evidence accumulation toward “yes” and “no” boundaries. Drift rates were estimated separately for each intensity level, and the block-wise prior log odds of a tone shaped both drift rate and the starting bias. Each trial culminates in a decision state defined by the boundary reached (choice) and the time taken to reach there (response time). Second stage: Confidence was modeled as an ordinal function of a baseline and three weighted inputs: likelihood of the observed decision state under the response-congruent hypothesis (i.e. tone-present or absent), its likelihood under the response-incongruent hypothesis, and the prior log odds of the choice. Priors could thus influence confidence ratings both indirectly (via drift or bias) and directly. **B.** First-stage parameters (Left→Right): At performance-calibrated stimulus intensities, drift rates (*v*) were less extreme in AH+ participants; priors shifted drift rates toward the expected boundary comparably across groups. The starting point (*w*) was biased toward the “no” boundary in both groups; priors shifted the starting point away from the expected boundary comparably across groups. Boundary separation (*a*) did not differ systematically by group. Non-decision times (*t_0_*) were decreased in AH+ participants. **C.** The contribution of the prior to drift rates relative to the contribution of stimulus intensity was increased in AH+ participants. **D.** Confidence scaled with decision-state evidence for the chosen stimulus hypothesis and was increased when the prior was congruent with the observed choice (solid line: prior log odds > 0; dashed line: prior log odds ≤ 0). AH+ participants reported greater confidence at matched levels of decision-state evidence. **E.** Second-stage parameters (Left→Right): AH+ participants exhibited higher baseline confidence. Confidence in both groups was sensitive to decision-state evidence for the congruent choice and the prior. The weight on every input was increased in AH+ participants. **F.** The weights assigned to decision incongruent evidence and the prior did not differ by group when assessed relative to the weight assigned to congruent evidence, inconsistent with a shift in weighting. Figures 3B-F plot means ± SEM; * p < .05, ** p < .01, *** p < .001, **** p < .0001. **G.** Weight of congruent evidence as a function of the informativeness of decision-state evidence (the AUC with which it discriminated tone-present from tone-absent trials), adjusted for evidence range. Points show partial residuals; lines are drawn from the multivariate model at mean±SEM. Across groups, participants with more informative decision-state evidence placed greater weight on this evidence. After accounting for informativeness and range, AH+ participants still assigned greater weights to congruent evidence.

Drift rates were estimated separately for each intensity level (0dB, I_25_, I_50_, and I_75_). The block-wise prior, defined as the normative log odds of tone detection based on task structure, modulated both drift rate and starting bias. This parameterization was designed to provide a highly specified account of block-effects on the first stage, minimizing the likelihood that systematic variation in choice and response times was misattributed to differences in confidence. See **Methods** for model specification, and **Figures S3** and **S4** for model comparison and parameter recovery.

AH+ participants exhibited dampened evidence accumulation, with weaker drift towards the “no” boundary on 0dB and I_25_ trials (0dB: median Δ_AH+–AH-_ = 0.30, W = 34,567, p < .0001; I_25_: median Δ_AH+–AH-_ = 0.18, W = 37,337, p = .001), and towards the “yes” boundary on I_75_ trials (median Δ_AH+–AH-_ = –0.18, W = 52,625, p = .0003; **Figure 3B**). Because intensity levels were participant-specific, we also verified that these group differences were not explained by differences in raw stimulus intensities (**Figure S6**). Baseline starting biases favored the non-detection boundary across participants (median = –0.17 [-0.21, -0.13], W = 64,211, p < .0001, logit-scale) but did not differ between groups (Δ_AH+–AH-_ = –0.06, W = 45,783, p = .610). Boundary separation did not differ between groups either (Δ_AH+–AH-_ = –0.002, W = 43,707, p = .671). Priors modulated the drift rate and starting bias in opposite directions (drift: median = 0.15 [0.11, 0.20], one-sample W = 143,227, p < .0001; bias: median = –0.26 [-0.28, -0.23], W = 37,779, p < .0001), with no group difference in the absolute magnitude of either effect (drift: Δ_AH+–AH-_ = 0.038, W = 43,035, p = .467; bias: Δ_AH+–AH-_ = 0.0019, W = 46,309, p = .455). While the prior’s absolute effect on drift was comparable across groups, its influence relative to the stimulus could still differ, given the weaker intensity-dependent drift in AH+ participants. To test this, we divided the prior’s effect on drift by the magnitude of the drift (given the stimulus presented on each trial) and averaged this ratio across trials. This quantity is comparable across participants, because everyone received the same distribution of intensities. Relative to the intensity-driven component of the drift rate, the prior carried greater weight in AH+ participants (Δ_AH+–AH-_ = 0.069, W = 38,881, p = .009; **Figure 3C**). AH+ participants also exhibited shorter non-decision times (median Δ_AH+–AH-_ = –89.3ms, W = 50,604, p = .007).

### Confidence alterations are consistent with an amplification of choice-evidence and the prior

We next asked how these aberrations in perceptual decision-making influence confidence. In the DDM, each decision ends in a decision state defined by the boundary reached (the choice) and the time taken to reach it (the RT)^54,55^. We quantified the likelihood of this terminal decision-state under both stimulus hypotheses (tone-present or -absent), conditional on the dynamics specified by each participant’s fitted DDM.

Decision-state evidence varied as expected with trial- and response-level features, including stimulus intensity, priors, and response times (**Figure S7**). Across trials, AH+ participants had weaker decision-state evidence for their choices (median Δ_AH+–AH-_ = –0.12, W = 53,074, p = .0001). This difference was observed across all intensities and responses, suggesting it was not simply driven by an increased rate of incorrect choices. Qualitatively, AH+ participants reported greater confidence at matched levels of this evidence, and both groups were more confident when the prior favored their choice (**Figure 3D**).

We formalized this result using a second-stage model that estimated baseline confidence, as well as weighting coefficients for three separate inputs: (1) decision-state evidence for the chosen stimulus hypothesis (“Congruent Evidence”), (2) decision-state evidence for the opposite stimulus hypothesis (“Incongruent Evidence”), and (3) the prior odds of the chosen stimulus hypothesis. Within a purely Bayesian framework, these parameters can be reparameterized as weights (or, in some idealized interpretations, precisions) assigned to decision likelihoods and priors. See **Methods** for model specification, and **Figures S3** and **S8** for model comparison and parameter recovery.

Across groups, participants were sensitive to evidence for their choice (Congruent: median = 0.68 [0.59, 0.76], one-sample W = 191,173, p < .0001), evidence for the opposite choice (Incongruent: median = –0.084 [-0.14, -0.017], W = 90,123, p = .0001), and the prior (Prior: median = 0.15 [0.10, 0.19], W = 148,122, p < .0001). AH+ participants exhibited a higher baseline confidence (β_0_: median Δ_AH+–AH-_ = 0.54, W = 39,889, p = .032) and placed greater weight on evidence for their choice (Congruent: median Δ_AH+–AH-_ = 0.25, W = 38,661, p = .007), evidence for the opposite choice (Incongruent: median Δ_AH+–AH-_ = –0.13, W = 49,452, p = .030), and the prior (Prior: median Δ_AH+–AH-_ = 0.13, W = 37,703, p = .002; **Figure 3E**). Relative weighting did not differ between groups in the second stage model (Incongruent: median Δ_AH+–AH-_ = 0.17, W = 41,309, p = .132; Prior: median Δ_AH+–AH-_ = 0.064, W = 42,542, p = .342; **Figure 3F**). Simulations suggest these differences in baseline and weights were unlikely to arise from estimation error in the first-stage model (**Figure S9**).

### Confidence weights in AH+ participants are only partially explained by differences in evidence quality

Because AH+ participants reached weaker decision states, the up-weighting of evidence is consistent with several interpretations. First, confidence may be simply rescaled to the range of available evidence (*confidence-normalization*). If true, evidence weights are expected to decrease as the range of evidence increases. Second, confidence may weight evidence by its reliability (*reliability-weighting*). If true, weights should instead increase with the informativeness of decision-state evidence. We defined “range” as the within-participant variance of decision-state evidence (log scale), and informativeness as the area under the ROC curve (AUC) with which decision-state evidence discriminated tone-present from tone-absent trials. The three confidence weights were then regressed on informativeness, range, group, and all two- and three-way interactions in a multivariate linear model.

Informativeness predicted the weight of evidence for the choice, consistent with the *reliability-weighting* hypothesis (Congruent: β = 0.33, p = .0003; **Figure 3G**). Conversely, informativeness did not predict the weight of evidence for the alternative or the prior (Incongruent: β = –0.094, p = .319; Prior: β = –0.035, p = .711). Range did not reliably predict any weight (all p ≥ .392). Accounting for informativeness, range, and all interactions within the multivariate model, AH+ participants still placed greater weight on all three inputs (choice: β = 0.26, p = .010; alternative: β = –0.25, p = .014; prior: β = 0.30, p = .004). No two- or three-way interactions were significant (all p ≥ .171). AH+ participants thus appeared to follow the same reliability-weighting rule, but with larger weighting of all inputs across levels of reliability.

### Perceptual and metacognitive signatures track different symptom profiles

Situated on the boundary between perception and belief formation, perceptual metacognition may be relevant to the mechanisms underlying both hallucinations and delusions. In exploratory analyses, we correlated each computational model parameter with hallucination symptoms (CHAT) and the four Peters et al. Delusions Inventory (PDI) dimensions: presence, distress, preoccupation, and conviction (**Figure 4**). Since symptoms were intercorrelated (ρ=.46-.79), we also report semi-partial correlations that partialled variance unique to each measure. All measures were Bonferroni-corrected across the family of clinical measures.

**Figure 4:**
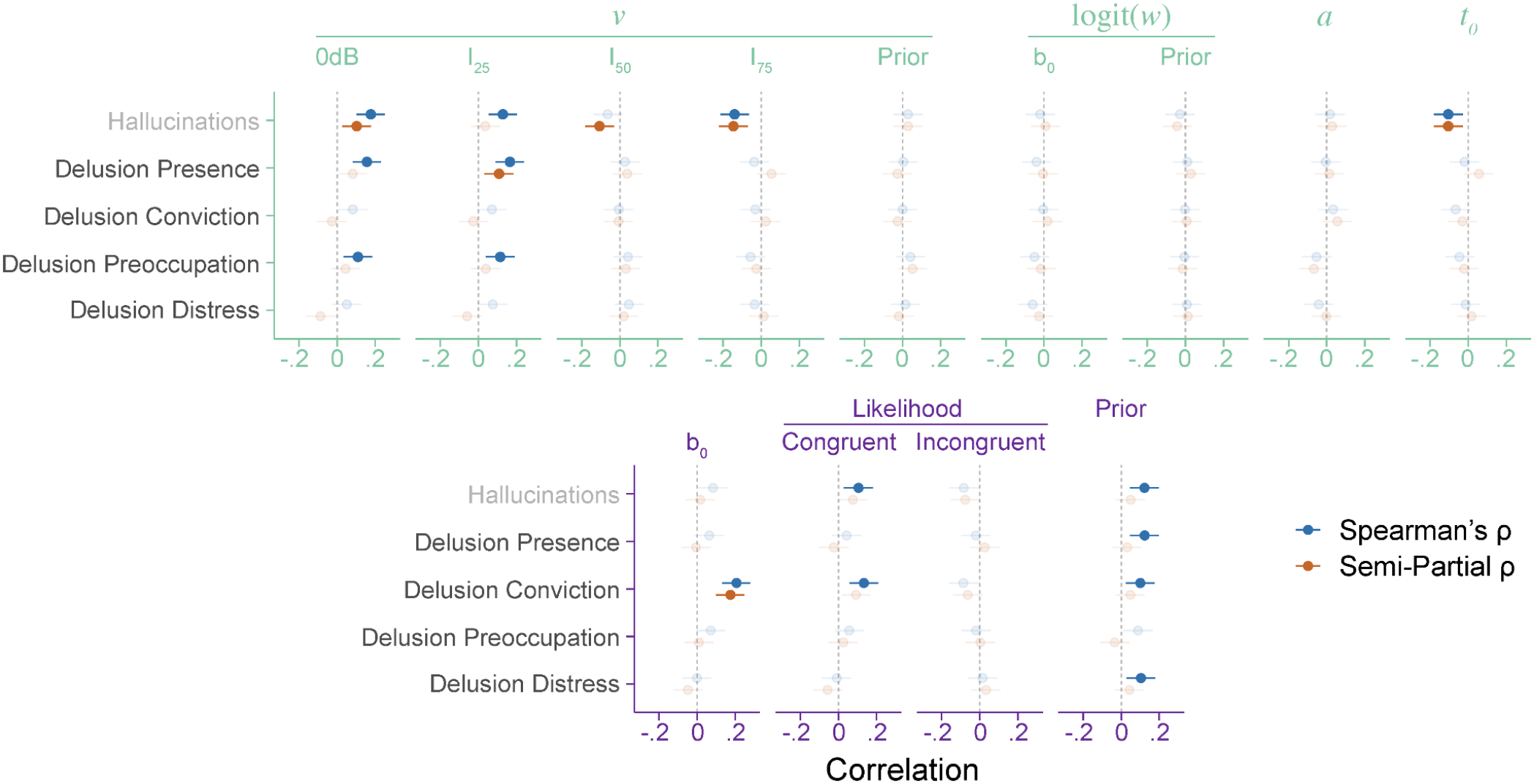
Exploratory correlations link perceptual and metacognitive parameters to distinct positive symptoms. Correlations between each computational parameter and symptom measure. Blue points show zero-order Spearman correlations. Since symptom measures were intercorrelated (ρ = .46–.79), we also report semi-partial correlations that reflect variance in the parameter uniquely explained by the measure. Opaque points mark associations surviving Bonferroni correction across the five symptom measures for each parameter, and error bars approximate 95% Fisher’s z-transformed CI using the Bonet and Wright (2000) formula. The top and bottom sections organize parameters from first- and second-stage models respectively. First-stage perceptual parameters (0dB drift, I_75_ drift, and t_0_) were most robustly associated with hallucinations. At Stage 2, confidence baseline was best associated with delusion conviction, whereas the weights assigned to response-congruent evidence and the prior tracked variance shared across hallucinations and delusions. Numerical correlations are provided in Tables S2 and S3.

First-stage parameters were associated mainly with hallucinations. At 0 dB, drift rate was positively correlated with hallucination symptoms (ρ = .18, p_corr_ < .001), delusion presence (ρ = .16, p_corr_ < .001), and delusion preoccupation (ρ = .10, p_corr_ = .023); however, only the association with hallucination symptoms remained after partialling (ρ_sp_ = .10, p_corr_ = .041). At I_25_, drift was positively correlated with delusion presence (ρ = .17, p_corr_ < .001), delusion preoccupation (ρ = .12, p_corr_ = .016), and hallucination symptoms (ρ = .13, p_corr_ = .005); only the association with delusion presence remained (ρ_sp_ = .11, p_corr_ = .028). At I_50_, no zero-order correlation was significant. At I75, drift was negatively correlated with hallucination symptoms, both at zero order (ρ = −.14, p_corr_ = .002) and after partialling (ρ_sp_ = −.15, p_corr_ < .001). Non-decision time was negatively correlated with hallucination symptoms (ρ = −.11, p_corr_ = .036), and this association remained identical after partialling (ρ_sp_ = −.11, p_corr_ = .036). Drift prior, baseline bias, bias modulation by the prior, and boundary separation were not correlated with any clinical measure.

Second-stage parameters showed a different profile. The confidence intercept correlated with delusion conviction (ρ = .21, p_corr_ < .001), and this association was unique to conviction (ρ_sp_ = .18, p_corr_ < .001). The weight assigned to evidence for the response-congruent hypothesis correlated with delusion conviction (ρ = .13, p_corr_ = .003) and hallucinations (ρ = .11, p_corr_ = .034), but neither remained after partialing (conviction: ρ_sp_ = .09, p_corr_ = .095; hallucinations (ρ_sp_ = .08, p_corr_ = .261), such that the explained variance may be shared across symptoms. The weight assigned to evidence for the response-incongruent choice was not correlated with any measure (all p_corr_ ≥ .130). Finally, the weight assigned to prior evidence correlated with delusion presence (ρ = .12, p_corr_ = .008), distress (ρ = .10, p_corr_ = .039), conviction (ρ = .10, p_corr_ = .050), and hallucinations (ρ = .12, p_corr_ = .008); however, no association remained after partialling (all |ρ_sp_| ≤ .05, p_corr_ > .99), so this also tracked variance shared across symptoms rather than any single one.

## Discussion

Studies controlling for first-order performance, typically with the meta-d’:d’ ratio, have largely found metacognitive efficiency to be preserved in psychosis. Here, by incorporating response times alongside conventional measures of accuracy and confidence, we reveal alterations across both perception and metacognition that accuracy-normalized measures are not designed to capture. These alterations reflect a dissociation in evidence-expectation weighting across perception and metacognition, and were associated with distinct symptom patterns.

Consistent with prior work^36,41,43^, AH+ participants in our study exhibited proportional reductions in d’ and meta-d’, leaving meta-d’:d’ ratios intact. Interpreted conventionally, this result locates the primary alteration in perceptual signal detection, rather than the “metacognitive efficiency” with which those decisions are transformed into confidence^10,31,40^. As noted before, however, this ratio may only provide a partial account of confidence formation. First, it treats accuracy as the yardstick of perception, overlooking evidence accumulation dynamics that are impaired in psychosis^34,48,49^ and known to shape metacognitive judgments^18–25^. Second, the ratio is by design insensitive to overall confidence level, and therefore cannot detect systematic biases in the calibration of confidence to underlying evidence.

Our threshold analysis demonstrates the first limitation. While AH+ and AH– participants became confident in tone-detection at comparable intensities, response times began to favor tone-detection at lower threshold intensities. This dissociation was driven by a selective reduction in the RT-threshold, such that an analysis limited to choices and confidence ratings would have missed the effect. Convergently, we found a weaker association between response times and confidence ratings in AH+ participants. These results suggest assessments of metacognitive ability should be evaluated in terms of both choice outcomes and response times.

We therefore sought an approach that evaluates confidence against the decision process jointly underlying choices and response times. Under the drift diffusion model (DDM), sensory evidence accumulates noisily over time, culminating in a decision state defined by the observed choice and response time. The likelihood of this decision state, determined under competing stimulus hypotheses, can be used in normative models of confidence^7,23,56^. The DDM rests on a strong empirical foundation for perceptual evidence accumulation with simple stimuli^57–59^ and has successfully been used in prior literature as the first-stage model in two-stage accounts of confidence^23,25^. Threshold crossing has also been linked to the emergence of perceptual awareness in near-threshold detection tasks^60,61^, providing a principled framework for testing how alterations in conscious stimulus perception may arise from differences in evidence integration.

Across the full sample, priors modulated drift rates toward the expected boundary, as commonly reported^54,62–68^. The starting point of evidence accumulation was conservatively located closer to the non-detection boundary, as has been reported in target detection tasks before^68^, and the starting bias shifted even farther from the detection boundary as tone base-rates increased. Interpreted at face value, priors thus modulated perceptual decision-making through two opposing routes: on one hand, they potentiated evidence accumulation toward the expected choice; on the other, they pushed the starting bias away from the expected choice, speculatively guarding against detection responses driven by expectations alone. While the effect of the prior on starting bias diverged from prior work^66,69^, this finding persisted in a reduced model in which priors modulated starting point alone, and parameter recovery showed that the two prior effects could be reliably separated (**Figure S4-S5**). This makes trade-offs between the two parameters an unlikely explanation.

The DDM also highlighted key group-differences in perceptual processing. AH+ participants exhibited less extreme drift rates, consistent with prior studies of individuals with psychotic illness^34,48,70,71^. This effect was most pronounced on tone-absent trials, where AH+ participants expressed drift rates less strongly oriented toward the “no” boundary. This provides a decision-level explanation for the increase in erroneous detections. Interestingly, the absolute effect of the prior on drift rates was comparable between groups; however, AH+ participants exhibited a greater relative weighting of the prior compared to the stimulus (c.f. ^33,35–39^).

AH+ participants also exhibited shorter nondecision times. While this result differs from recent findings in diagnostically ascertained samples^34,48,70^, faster RTs have been reported among individuals with vs. without hallucinations at least once before^72^. Response timing in AH+ participants thus reflected opposing differences in evidence accumulation and nondecision processes, underscoring the importance of distinguishing decision-related and decision-unrelated components when interpreting behavioral response times.

Some cognitive models of psychosis implicate decreased decision caution^73,74^, whereby individuals commit to decisions on less evidence. In principle, this account could explain the dissociation between RT and confidence thresholds without appealing to a separate alteration in confidence formation: committing on less evidence would directly lower the RT threshold while the weaker resulting evidence would fail to raise confidence, thereby dissociating the two thresholds. Two observations argue against this account. First, neither boundary separation nor starting bias, which together index how much evidence is required to commit to each response, differed systematically between groups. Second, a simple reduced-caution account predicts that confidence would be equal across groups at matched levels of decision-state evidence and lower in AH+ participants when the evidence differential is highest, i.e. at the shortest response times. Instead, AH+ participants reported higher confidence than AH- participants across levels of decision-state evidence, RT quintiles, stimulus intensities, and responses.

Our second-stage model revealed distinct alterations in confidence formation. Consistent with prior work, both groups appeared to discount decision-state evidence under the response-incongruent hypothesis and to draw on prior evidence beyond its modeled effects on the perceptual decision^26–29,75–78^. Confidence in AH+ participants began from an elevated baseline and scaled more steeply with all inputs: evidence for the response-congruent stimulus hypothesis, evidence for the alternative hypothesis, and prior evidence. Notably, while priors exerted a greater *absolute* effect on confidence, their weight *relative* to decision-state evidence was preserved.

But how should the larger weights in AH+ participants be interpreted? Two accounts make distinct predictions. Under a *confidence-normalization* account, confidence weighs weaker evidence more heavily to sustain confidence despite poorer perceptual evidence. If this were true, confidence may be inappropriately maintained––or even elevated––on the basis of a signal that poorly discriminates the presence of stimuli. Conversely, under a *reliability-weighting* account, confidence would weight evidence in proportion to how well it discriminates stimulus presence from absence. While seemingly protective, this arrangement could leave confidence increasingly dependent on factors other than the percept itself, such as prior expectations.

At the sample level, our data favored the *reliability-weighting* account. Irrespective of group, participants placed greater weight on decision-state evidence when evidence was more informative, whereas the range of evidence played at most a minor role. The weight assigned to prior expectations conversely showed no consistent relationship with decision-state informativeness, such that prior-weighting did not increase in participants with less informative decisions. However, *reliability-weighting* did not fully account for the group difference. Even after accounting for the informativeness and range of their decision-state evidence, AH+ participants assigned greater weight to every input, suggesting an alteration in confidence formation that these properties of the evidence do not explain. This amplification may counteract the reduction in decision-state evidence; however, it importantly cannot restore information lost during perception. This offers an account for why high-confidence judgments may accompany erroneous detections in AH+ participants.

Collectively, our findings reveal an apparent paradox in metacognition. Confidence in AH+ participants was at once less responsive to stimulus evidence, yet more responsive to the internal evidence generated by perceptual decision-making. Our analyses agree with prior findings that the perceptual stage is impaired^35–38^, such that terminal decision states carry poorer diagnostic information about whether stimuli are present. The second stage is also altered, with confidence changing more steeply with changes in decisional evidence. Because the perceptual loss outweighs the metacognitive gain, confidence in AH+ participants may become less tied to the external world.

Because perceptual metacognition is thought to lie at the interface between sensory processing and belief formation, we also reasoned that the computational alterations observed here may be relevant not only to hallucinations but also to delusions. Despite the crudeness of our clinical measures, our analysis of clinical symptoms revealed a coherent division between the two stages of processing. At the perceptual stage, alterations in evidence accumulation were tied most closely to hallucinations. Weaker accumulation toward the tone-absent boundary when no tone was presented, weaker accumulation toward the tone-present boundary for the most intense tones, and shorter nondecision times were each associated with current hallucination severity, independently of delusional features. Broadly, hallucinations thus appeared to be linked to how sensory evidence was accumulated. At the metacognitive stage, the clinical profile shifted to delusions as well. Baseline confidence was uniquely associated with delusional conviction. This association is coherent at a computational level (since both index how strongly something is held to be true) and may thus track a shared property of certainty rather than a particular symptom domain. The weight on prior evidence, by contrast, was non-uniquely associated with measures spanning hallucinations and delusional dimensions, suggesting a general feature of psychosis proneness rather than a symptom-specific one. We contextualize these findings within theories that place belief formation within the cascade of events leading to hallucinations^35,79^.

These findings also carry a methodological implication. Metacognitive efficiency can be preserved despite meaningful differences in how confidence is generated. Preserved efficiency should therefore not be read as evidence that confidence formation is unaltered. Jointly modeling choices, response times, and confidence offers a means of distinguishing these possibilities, often using data that are already collected.

### Considerations and limitations

Several considerations bear on the interpretation of these findings. First, our second-stage model of perceptual metacognition depends on the validity of the generative model used to characterize perceptual decision-making. We chose the DDM for its strong evidence base and successful use in two-stage models of confidence. decision-state evidence from the observed choice and response time indeed varied with task variables and response times in expected directions. Yet, this index of decision-state evidence remains an inferred rather than observed measure (though see ^7^), so the possibility remains that some second-stage effects reflect artifacts of first-stage model misspecification. Independent measures such as pupil dilation^16,80–82^ or electrophysiological markers^83^ could provide complementary measures of implicit certainty in future work.

Second, within the normative framework adopted here, we use task-defined prior probabilities to quantify how stimulus statistics contribute to perceptual decision-making and metacognition. Disentangling whether differences arise from learning or from the weighting of learned information is beyond the scope of this study and remains an important open question in the field.

Third, we deliberately stratified our sample by symptom status rather than diagnostic status, because the conditioned hallucinations paradigm provides a continuous measure of hallucinatory experience across both clinical and non-clinical populations^32,36^. Accordingly, the AH– group represents a symptom-absent rather than normative control group. Future work can build upon this approach to determine how these computational features relate to distinct clinical presentations.

Fourth, our second-stage analysis adopts an explicit sequential framework in which confidence is evaluated against the output of the perceptual decision process. Alternative accounts propose that evidence supporting choice and confidence accumulate via partially parallel integrators rather than purely sequential computations^9,30,84^. Under the extreme case in which choice and confidence formation are fully parallelized, DDM-derived perceptual certainty would not necessarily represent input to the metacognitive apparatus. Importantly, however, the decoupling between perception and metacognition observed here does not require confidence to be generated exclusively from the same evidence stream as choice.

Fifth, our task required participants to initiate their confidence report at the moment of the perceptual response. participants either released the response key quickly (low confidence) or held it down as the confidence bar filled. This design was intended to anchor confidence judgments to the evidence available at the time of the perceptual decision, minimizing post-decisional evidence accumulation. For the same reason, we did not adopt existing dynamic models in which confidence is shaped by post-decisional evidence accumulation (e.g., 2DSD^23^). Nevertheless, some post-decisional processing may have occurred during the reporting interval, even if brief tone presentation (1000 ms) likely constrained continual sensory evidence accumulation. The extent to which post-decisional processes alter confidence in psychosis remains a question for future research.

Finally, our clinical symptom analyses were exploratory, cross-sectional, and based on self-report. Associations were modest, and two associations departed from the broader pattern: drift rates for weak tones (I_25_) showed a unique association with delusion presence rather than hallucinations, and drift for threshold-level tones (I_50_) showed a unique association with hallucinations that was absent at zero order, consistent with a suppression effect across intercorrelated measures. A further constraint is that we lacked the data to resolve hallucinations into dimensions comparable to the PDI. Dimensional assessments of hallucinations, together with confirmatory testing in clinical samples, will be required to determine whether the computational signatures identified here map onto their respective symptom domains or onto broader computational dimensions that cut across them.

## Conclusions

Our findings reveal computational alterations in perceptual decision-making and metacognition that accuracy-normalized measures do not fully capture. During perception, AH+ participants appeared to extract less evidence from stimuli, shifting the relative weighting toward priors. During metacognition, confidence operated at a higher gain, weighting every input more heavily from an elevated baseline. Because this amplification cannot restore information lost during perception, it may lend greater confidence to a signal that is less reliable to begin with. Our exploratory associations also suggest that the two stages may relate to distinct dimensions of psychotic experience: altered evidence accumulation during perceptual decision-making was largely associated with hallucinations, whereas information weighting during metacognition was additionally associated with delusions. Taken together, these findings suggest that how sensory evidence is gathered and how strongly the resulting percepts are endorsed may make separable contributions to hallucinogenesis.

## Methods

### Participants

Participants (N=766) aged 18-65 were enrolled as part of a study characterizing the relationship between perception and cognition in psychosis^85^. Recruitment occurred through community partners who work with individuals with psychotic-like experiences, social media, and Amazon MTurk. Individuals with a known history of neurological disorders or current substance use were excluded based on a screening questionnaire. All study procedures and materials were approved by Yale University’s Institutional Review Board.

### Conditioned Hallucinations Task

Participants completed a sensory-detection paradigm that leverages associative learning to induce hallucination-like percepts^36^ (**Figure 1A**). Prior to the main task, two 40-trial adaptive staircases (QUEST algorithm) probed each participant’s psychometric function and derived tone intensities corresponding to their 25%, 50%, and 75% detection thresholds (I_25_, I_50_, and I_75_) (**Figure 1B**). This procedure empirically calibrated stimulus intensities to each participant’s psychometric function before the main task, so that stimulus intensities were expressed on a common, detection rate-matched scale.

On each trial of the main task, a visual checkerboard stimulus cued the onset of a 1000ms 1kHz tone embedded in white noise. The tone was either sampled from the individually calibrated intensity set or omitted. Participants indicated via keypress whether they heard the tone (2AFC) and then held the response key to advance a confidence bar in five increments (“Unsure” to “Certain”). Requiring participants to either quickly release (low confidence) or maintain the response key (high confidence) encouraged an initial confidence judgment at the moment of choice. As such, choices and confidence ratings likely drew on comparable evidence, with limited opportunity for confidence to incorporate evidence accumulated afterward^20,23–25^.

Our response structure thus yielded three trial-wise measures: binary detection response (choice), continuous response latency (first-order response time, RT), and hold duration (confidence rating). Tone expectations were manipulated by systematically varying the distribution of tone intensities across twelve 30-trial blocks (**Figure 1C**). Early blocks were enriched with threshold-intensity tones to establish a strong auditory expectation; later blocks conversely included more trials with low-intensity and absent tones, to probe erroneous tone-detection responses.

### Clinical Data

The conditioned hallucinations paradigm is established as a continuous index of hallucination propensity across clinical and non-clinical populations^32,36^. Following prior work, participants were classified by the presence (AH+) or absence (AH–) of auditory hallucinations using the Chicago Hallucination Assessment Tool (CHAT)^51,53^. Hallucination presence was defined as any endorsement on items 4-8 of the auditory hallucinations screener; items 1-3 were excluded as they are endorsed at high rates in the general population and are not specific to hallucinatory experience^86–88^. Participants also completed the Peters Delusion Inventory (PDI), which indexes the presence of delusional beliefs along with associated conviction, preoccupation, and distress^52^.

### Participant Exclusion

Participants were excluded *a priori* if their detection responses were not sensitive to auditory stimulus intensity on the main task. This was operationalized as a non-positive coefficient in a logistic regression of detection responses on intensity (one-tailed Wald test). The final sample comprised N=660 participants (*n*_AH+_= 470; *n*_AH–_= 190). Sample characteristics are provided in the **Supplementary Information**.

### Trial Exclusion

We excluded trials with implausibly fast (< 0.1 s^89^; approx. -5SD of the log-RT distribution) or excessively slow (> 6s; approx. +4SD) response times, removing 0.36% of all trials.

### Meta-d’/d’ Analysis

We computed the canonical meta-d’/d’ratio using the *statConfR* package in R^31,40,90^. Perceptual sensitivity, d’, was calculated as the standardized difference between hit rates and false alarm rates. Metacognitive sensitivity, meta-d’, was quantified as the signal detection capacity theoretically required to produce the observed pattern of confidence ratings across correct and incorrect responses. The ratio of these measures, meta-d’/d’ (metacognitive efficiency), normalizes metacognitive ability by individual differences in detection accuracy. Because signal-detection approaches require binary stimulus conditions, we restricted the main analysis to I75 vs tone-absent trials; results were unchanged when I_25_ or I_50_ trials were used as signal-present instead (**Figure S1**).

### Detection Threshold Analysis

Under a well-calibrated system, first- and second-stage readouts should be equally sensitive to the presence of stimuli. To test this, we determined the auditory intensities above which “yes” responses became faster and more confident than corresponding “no” responses (RT and confidence thresholds, respectively) . Because each participant’s stimulus set was calibrated to their own sensory sensitivity, the resulting thresholds are expressed on a comparable scale across measures and individuals. Perfect alignment among choices and confidence would predict that both thresholds fall at I_50_.

To estimate these thresholds, we fit separate hierarchical linear models for log-transformed response times and confidence ratings using R’s *lme4* package. Stimulus intensity, response, group (AH+, AH–), and all interactions were included as fixed effects. Random slopes and intercepts were included for block, nested within subject, to account for both subject- and block-level variation. Thresholds were then derived as the stimulus intensity at which model-predicted measures (RTs or confidence ratings) equalized for the two responses. Standard errors and 95% confidence intervals were obtained using the delta method.

We compared each group’s RT and confidence thresholds against the 0.5 benchmark, between groups, to each other within-group, using two-sided Wald z-tests (Bonferroni corrected across 8 tests). Since RT and confidence thresholds were estimated in separate models, comparisons between them did not account for within-participant correlation. If this correlation is positive, as is expected, the between-measure test would be conservative.

### Two-Stage Model of Choice, Response Time, and Perceptual Certainty

We next modeled perceptual decisions and confidence ratings within a two-stage computational architecture. The first-stage model described the generative perceptual process jointly underlying choices and response times, whereas the second-stage model characterized how the outputs of that process shape downstream confidence.

Our first-stage model was grounded in the drift diffusion model (DDM), which formalizes perceptual decision-making as noisy evidence accumulation toward one of two decision boundaries^54,55^. The boundary reached determines the final choice, and the time taken to reach the boundary determines the RT. The canonical DDM is governed by four free parameters: drift rate *v*, which captures the mean direction and rate of evidence accumulation; boundary separation *a*, which determines the amount of evidence required before committing to a choice; starting bias *w*, which captures the initial (i.e., pre-accumulation) tendency toward either boundary; and non-decision time *t_0_*, which represents the total duration of non-decisional processes, e.g. sensory encoding and motor execution.

We fit independent drift rates to each stimulus intensity *i* ∈ *I* to avoid parametric assumptions about the mapping between evidence strength and drift rate, *v*. Priors were modeled as the *a priori* log odds of tone detection in the current block, i.e. *logit* (π), thus reflecting the idealized prior signal available from the statistical structure of the task.

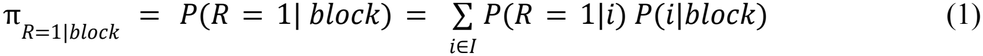

To specify a theoretically complete account of perceptual decision-making, we allowed π to influence both the rate and starting point of evidence accumulation, consistent with prior work demonstrating that expectations can modulate both parameters^54,65–68^. Model comparisons favored this specification over models in which the prior affected only one parameter or neither (**Figure S3**). Moreover, allowing priors to influence perceptual decision-making through both routes increases the likelihood that effects of the prior found in the second-stage model reflect genuine contributions to metacognition rather than unmodeled perceptual bias at the first stage. Parameter fits were optimized via maximum likelihood using first-passage time density approximations implemented in R’s *fddm* package^91–93^.

Our second-stage model built on normative accounts of perceptual confidence as posterior inference over competing hypotheses^6,56,94,95^. In particular, trial-wise confidence ratings are modeled as as a function of the posterior log odds of the chosen hypothesis, tone-present or -absent^7,19,56,96,97^:

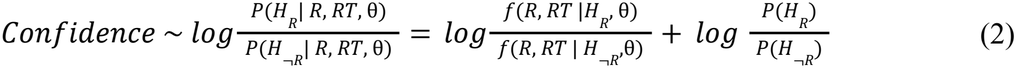

Where *H_R_* and *H*_¬*R*_ represent stimulus hypotheses (tone presence or absence) corresponding with the chosen and unchosen responses. θ denotes the DDM parameter set consisting of *a*, *w*, and *t_0_* . *f*(*R*, *RT* |*H_R_*, θ) and *f*(*R*, *RT* |*H*_¬*R*_, θ) denote likelihoods of the observed response and RT under the DDM for the response-congruent hypothesis and the response-incongruent hypothesis, respectively. To calculate these hypothesis-level likelihoods, we marginalize first-passage times over the intensities because the true physical intensity is not observed by the participant^7,19,75^.

The second-stage model estimated baseline confidence, along with the weights assigned to three inputs: the log-likelihood of the observed response and RT (i.e., the terminal decision state) under the response-congruent hypothesis, the log-likelihood of the same data under the response-incongruent hypothesis, and the prior log odds favoring the chosen response. We separated the two likelihood terms because confidence may systematically discount evidence incongruent with the chosen response^75–78^, and model comparisons favored this specification over simpler alternatives (**Figure S3**). Splitting the prior in the same way did not improve fit. Coefficients were estimated within an ordinal model of confidence:

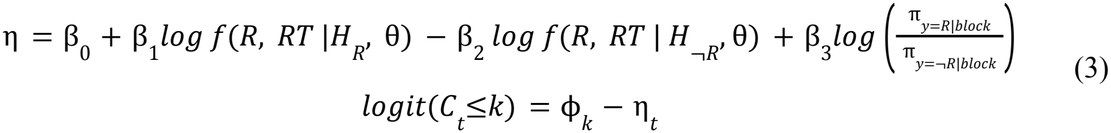

Where *C_t_* is the confidence rating and *k* indexes ordinal thresholds, **φ**. The final term denotes the normative prior odds of the response-congruent hypothesis in the current block. Within the formulation, β_2_ /β_1_ and β_3_ /β_1_ denote the relative weighting of response-incongruent evidence and prior expectations relative to decision-congruent evidence. For an ideal observer, both ratios equal one, corresponding to Bayes-optimal integration of the likelihood and prior.

To place subject-level coefficients on a common scale, we fix the lowest ordinal threshold at zero (for identifiability), estimate the remaining *K* − 2 thresholds from pooled group-level data, then hold these thresholds fixed when estimating subject-specific coefficients, including intercept β_0_.

We modeled the stages sequentially rather than adopting established joint models of choices, response times, and confidence ratings (e.g., ^22,23,98^) for several reasons. First, our approach generalizes the logic of accuracy-normalized measures such as meta-d’:d’, which evaluates confidence against an independent account of first-order performance, but replaces accuracy with the full decision state. Second, because second-stage parameters were estimated conditional on first-stage optima, we enforce a strict feedforward mapping in which the first-stage model provides an account of choices and response times before confidence is considered.

Alterations are therefore attributed to confidence formation only when they are not predicted by the perceptual process that choices and response times reveal. Third, decision-state evidence is computed solely based on the decision itself. The weight assigned to this state in the confidence model therefore indexes how strongly confidence follows the decision.

### Clinical-computational associations

Associations between computational parameters and clinical measures were examined for hallucination severity (CHAT) and each Peters et al. Delusions Inventory (PDI) dimension (presence, distress, preoccupation, and conviction). We first computed zero-order Spearman correlations to index the overall association between computational parameters and clinical measures. Because clinical measures were substantially intercorrelated, however, we additionally computed semi-partial correlations, in which the remaining clinical measures were partialled out of the target measure but not the parameter. The semi-partial correlation therefore reflects the association between the parameter and the variance unique to that clinical measure. Comparing zero-order and semi-partial correlations can thus highlight whether an association reflects variance shared across symptom measures or variance specific to a given measure. P-values were separately corrected for zero-order and semi-partial correlations using Bonferroni correction across the family of clinical measures. This analysis was exploratory and not intended to establish causal or mechanistic relationships.

