## Supplementary Information for "Response times reveal dissociable deficits across perceptual decision-making and metacognition in individuals with hallucinations"

#### Table S1: Sample Characteristics

| | | **AH-** | **AH+** | **Statistic** | ***p*-value** |
|---|---|---|---|---|---|
| **Number of Participants** | | | | | |
| Total | *n* | 190 | 470 | | |
| **Age** | | | | | |
| Years | *mean (SD)* | 39.0 (10.5) | 36.6 (13.7) | $t(452) = -2.49$ | 0.13 |
| **Sex** | | | | | |
| Female | *n (%)* | 104 (54.7) | 339 (72.1) | $\chi^2(1) = 17.763$ | **< .0001** |
| **Patient Health Questionnaire (PHQ-9)** | | | | | |
| Total Score (out of 27) | *mean (SD)* | 3.36 (4.75) | 0.319 (1.90) | $t(214) = -8.56$ | **< .0001** |
| **Chicago Hallucination Assessment Tool (CHAT)** | | | | | |
| Total Items 4-8 (out of 5) | *mean (SD)* | 0 (0) | 2.86 (1.37) | $t(469) = 45.2$ | **< .0001** |
| **Launay-Slade Hallucination Scale-Revised (LSHS-R)** | | | | | |
| Total Score (out of 48) | *mean (SD)* | 0.689 (3.14) | 17.0 (10.5) | $t(623) = 30.4$ | **< .0001** |
| **Peters et al. Delusion Inventory (PDI-21)** | | | | | |
| Total Score (out of 21) | *mean (SD)* | 1.72 (2.35) | 7.73 (4.47) | $t(616) = 22.5$ | **< .0001** |
| Distress (out of 5) | *mean (SD)* | 1.91 (0.871) | 2.38 (1.03) | $t(172) = 4.69$ | **< .0001** |
| Preoccupation (out of 5) | *mean (SD)* | 1.99 (0.798) | 2.65 (0.885) | $t(164) = 7.41$ | **< .0001** |
| Conviction (out of 5) | *mean (SD)* | 3.30 (0.990) | 3.68 (0.808) | $t(134) = 3.67$ | **= .0003** |
| **Raven Progressive Matrices (RPM)** | | | | | |
| Total Score (out of 9) | *mean (SD)* | 4.15 (1.37) | 3.59 (0.449) | $t(350) = -4.79$ | **< .0001** |

### Metacognitive Efficiency does not differ between groups at any signal intensity

We report in the main body that meta-d’:d’ ratios did not differ between groups ($W = 43,413$, $p = .736$). This analysis treated $I_{75}$ trials as signal-present because meta-d' estimation requires positive first-order sensitivity (d’), which was not uniformly the case at $I_{25}$ and $I_{50}$ ($I_{25}$: n[d’ > 0] = 614 [93%]; $I_{50}$: n[d’ > 0] = 652 [98.8%]; $I_{75}$: n[d’ > 0] = 660 [100%]). Nonetheless, the group result was unchanged when treating other intensity levels as signal-present (meta-d’:d’ ratio: $I_{25}$: $W = 34,204$, $p = .756$; $I_{50}$: $W = 40,480$, $p = .918$; where d’ > 0). The proportion of participants meeting the positive d' criterion did not differ between AH+ and AH− groups at a .05 significance threshold ($I_{25}$: Fisher's exact test, $p = .098$; $I_{50}$: $p > .99$).

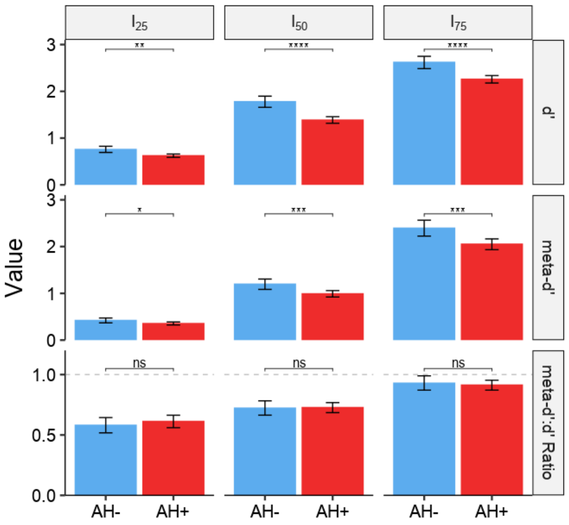


**Figure S1.** Group differences in d’ (perceptual sensitivity), meta-d’ (metacognitive sensitivity), and meta-d’:d’ ratio (metacognitive efficiency), with $I_{25}$, $I_{50}$ or $I_{75}$ trials treated as signal-present against tone-absent trials. Only participants with d' > 0 at a given intensity are included ($I_{25}$: n = 614; $I_{50}$: n = 652; $I_{75}$: n = 660). Group differences were assessed using Wilcoxon rank-sum tests. (Means ± 95% bootstrap confidence intervals; * $p < .05$, ** $p < .01$, *** $p < .001$, **** $p < .0001$)

### Response times and confidence thresholds

Participant-level RT and confidence thresholds were computed from each model’s participant-specific coefficients (fixed plus random effects), as the stimulus intensity at which predicted values for the two responses were equal. The two thresholds were positively correlated across participants (AH–: $\rho = 0.27$, $p = .0005$; AH+: $\rho = 0.36$, $p < .0001$). Because RT and confidence thresholds were estimated in separate models, the Wald tests comparing them treated the two estimates as independent. Given the positive correlation between measures, the standard errors of these differences are likely overestimated, making the tests conservative.

To relate the threshold analysis to conventional measures, we correlated each threshold with metacognitive efficiency. Metacognitive efficiency was negatively correlated with the confidence threshold (confidence threshold: $r = -.20$, $p < .0001$) but only weakly related to the RT threshold ($r = -.07$, $p = .071$) and unrelated to the difference between the two thresholds ($\Delta_{\text{Conf-RT}}$: $r = -.06$, $p = .190$). Metacognitive efficiency thus appears blind to response time-specific properties, including the dissociation between RT and confidence thresholds observed in AH+ participants.

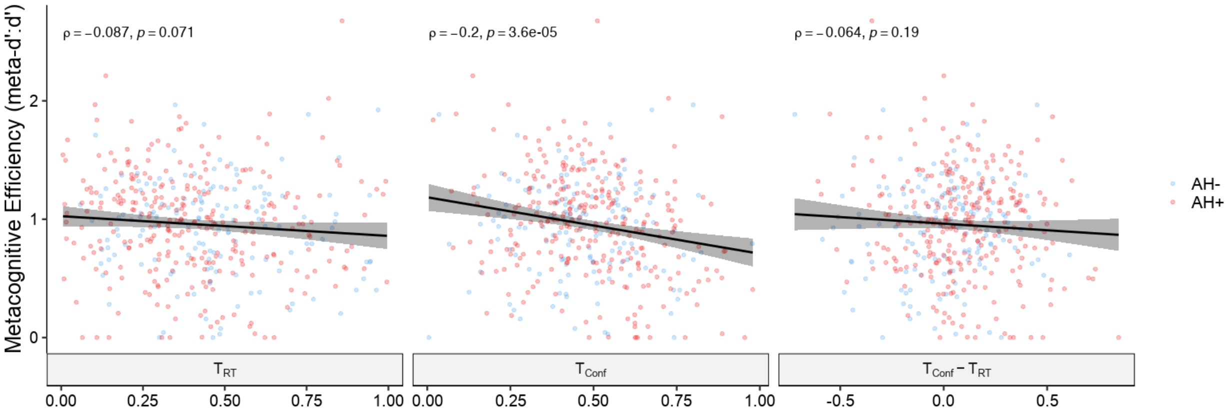


**Figure S2.** Metacognitive efficiency (meta-d':d') against the RT threshold (Left), the Confidence threshold (Center), and the difference between them (Right). Thresholds are in calibrated intensity units, where 0.5 corresponds to $I_{50}$.

### Model Comparisons

We compared four model specifications to test how priors should enter our DDM: no prior effect, an effect on starting point only, an effect on drift rate only, or an effect on both. Relative to the model without prior effects, AIC decreased when the prior was allowed to influence starting point, drift rate, or both. Conversely, relative to the full model, removing the prior's effect on drift rate, starting point, or both increased AIC. We therefore retained the full specification, in which the prior modulated both parameters.

We also compared confidence models of increasing complexity. The simplest predicted confidence from the posterior log odds of the chosen response, applying a single weight to the sum of the log-likelihood ratio and the log prior odds. Separating the likelihood and prior terms reduced AIC, and separating the likelihood further into response-congruent and response-incongruent terms reduced it further. Splitting the prior in the same way did not improve fit. Removing terms from the most complex model produced the same ordering, supporting the three-weight specification used in the main text.

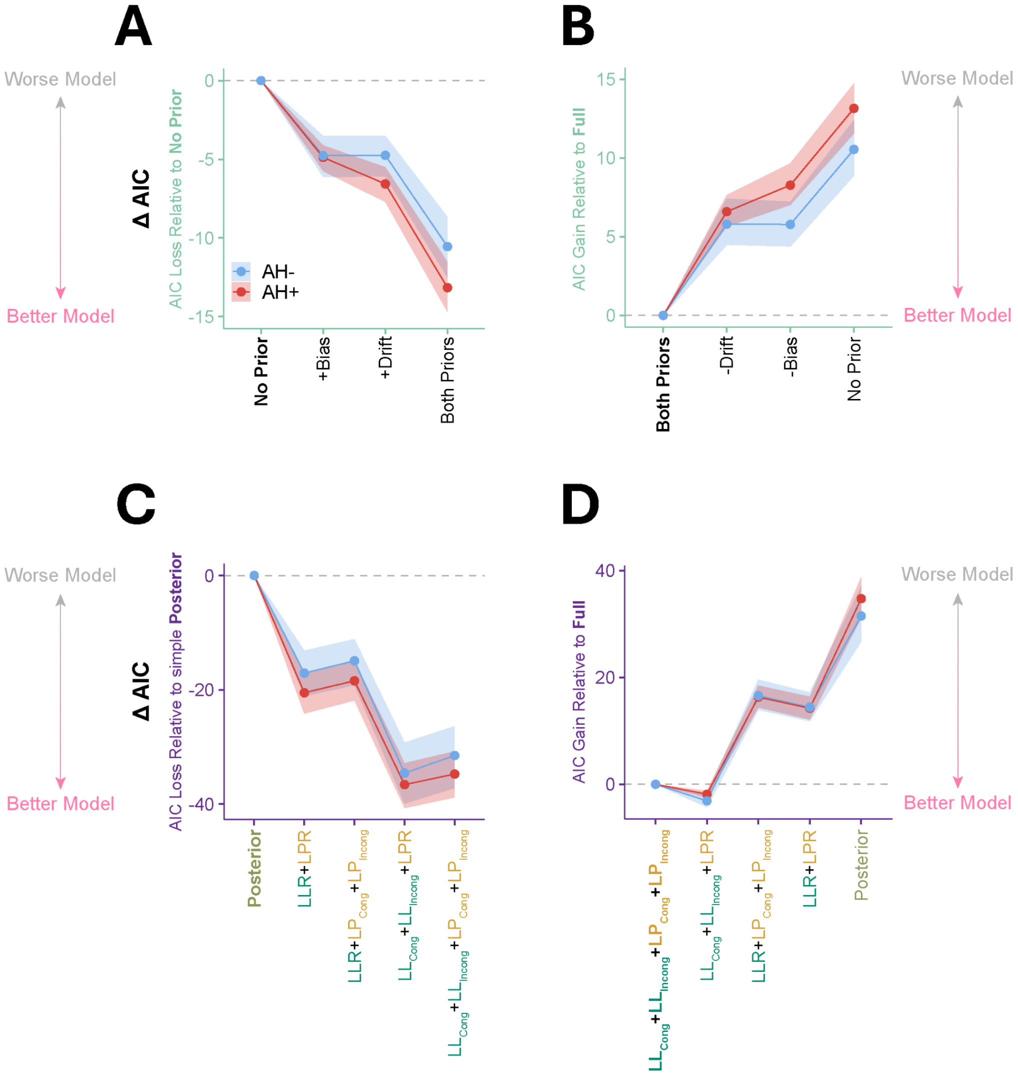


**Figure S3. Model comparisons. A.** Change in AIC relative to a first-stage model without prior effects, when the prior influences starting point, drift rate, or both. **B.** Change in AIC relative to the full first-stage model when the prior’s effect on drift rate, starting point, or both is removed. **C.** Change in AIC relative to a second-stage model with a single weight on the posterior log odds, when the likelihood and prior terms are separated, the likelihood is split into response-congruent and response-incongruent terms, and the prior is additionally split. **D.** Change in AIC relative to the four-weight second-stage model when terms are removed. (Means ± 95% bootstrap confidence intervals.)

### First-stage Parameter Recovery

We simulated choices and response times from each participant’s fitted first-stage parameters using their own trial sequence, and refit the model to the simulated data. Fits converged for all 660 participants. In both groups, recovered values corresponded closely to generating values for all drift diffusion model parameters ($r = .932$-$.997$, $p < .0001$). Calibration slopes were close to unity (0.991–1.03), all intercepts were near zero (-0.0063–+0.022), and bias relative to the standard deviation of generating parameter values was negligible ($\leq 0.032$). RMSE was small relative to the parameter range across subjects (0.016–0.058), indicating the model reliably recovered individual differences in its parameters.

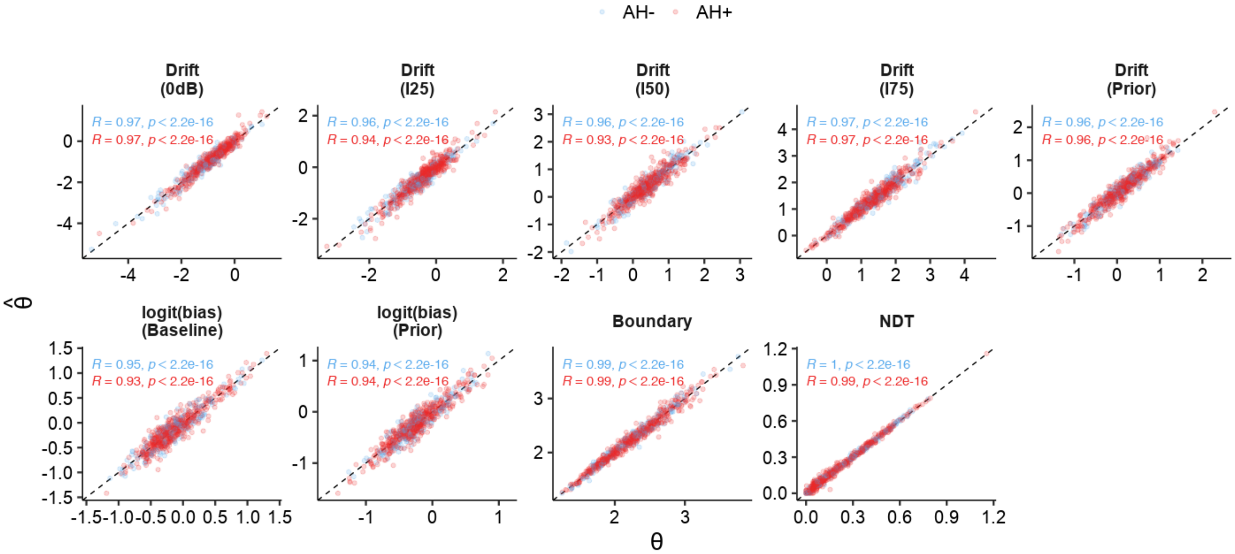



**Figure S4. First-stage parameter recovery.** Recovered parameter values (y-axis) plotted against generating values (x-axis) for each drift diffusion model parameter. Each point is one simulated participant; the dotted line marks identity.

### Separating the prior's effects on drift rate and starting point

Because the prior's negative effect on starting point runs counter to prior work, we tested whether it reflected a trade-off with the prior's effect on drift rate. As shown in **Figure S4**, parameter recovery was excellent for both prior parameters, indicating the model could reliably separate the influence of expectations on the rate and starting point of evidence accumulation. The correlation between the two recovered parameters also matched that between generating parameters ($r = –.64$ vs. $-.67$). Moreover, the negative effect on starting point persisted in a reduced model in which the prior influenced starting point alone (AH–: $\beta = –0.13$, 95% CI = [-0.16, -0.09]; AH+: $\beta = –0.14$, 95% CI = [-0.16, -0.11]). The negative starting-point effect is therefore unlikely to arise from a trade-off with the prior's effect on drift rate.

Because tone base-rates in our design were correlated with task progress, however, the negative effect of priors on starting bias may partly reflect time-dependent changes in response strategy, as may be related to fatigue or practice. We therefore interpret the effect with caution.

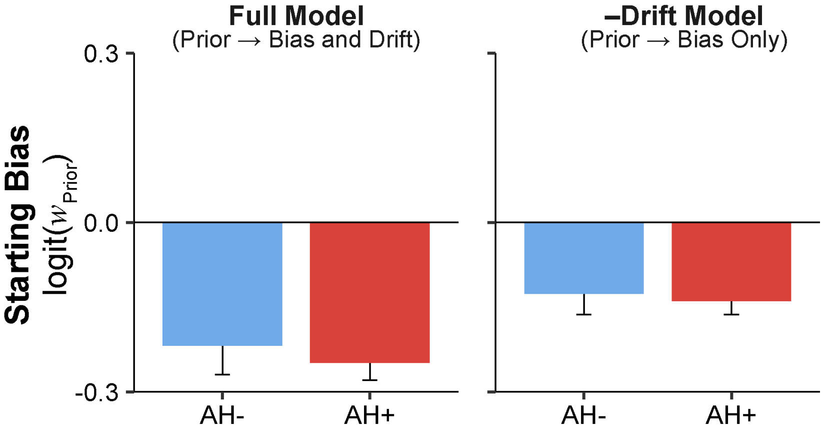


**Figure S5.** Estimates of the prior's effect on starting point (logit scale), by group. Left: the full model, in which the prior influenced both drift rate and starting point. Right: a reduced model, in which the prior influenced the starting point only. Negative values indicate a starting point shifted away from the boundary favored by the prior. (Means ± 95% bootstrap confidence intervals.)

### Raw stimulus intensities

Since stimulus intensities were calibrated to each participant's detection rates, group differences in drift rates could in principle reflect differences in the physical stimuli rather than in their processing. Calibrated intensities did not differ between groups at any level (Wilcoxon rank-sum: $p \geq .194$). Adjusting for participant’s raw intensities as a covariate reduced the group differences in $I_{25}$ and $I_{75}$ drift, but both remained significant ($I_{25}$: $\beta_{AH+} = 0.15$, $t = 2.82$, $p = .005$; $I_{75}$: $\beta_{AH+} = -0.19$, $t = -3.56$, $p = .0004$). Drift at $I_{50}$ still did not differ between groups ($\beta_{AH+} = -0.05$, $t = -1.11$, $p = .269$). AH+ and AH− participants thus received physically comparable stimuli, and the reduced drift in AH+ participants was not explained by differences in raw stimulus intensity.

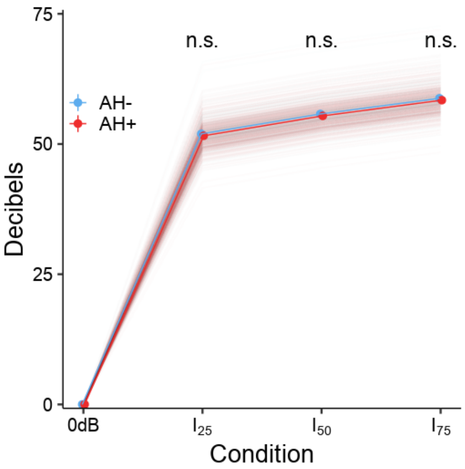


**Figure S6.** Calibrated stimulus intensities (dB) at I25, I50 and I75, by group. (Means ± 95% bootstrap confidence intervals.)

### Decision-state evidence varies with stimulus intensity, prior and response time

Decision-state evidence, computed from each trial’s observed choice and response time, varied sensibly with trial- and response-level features, including stimulus intensity, block-wise priors and response times. Consistent with an overall decrement in perceptual processing, decision-state evidence was lower in AH+ participants across every feature examined.

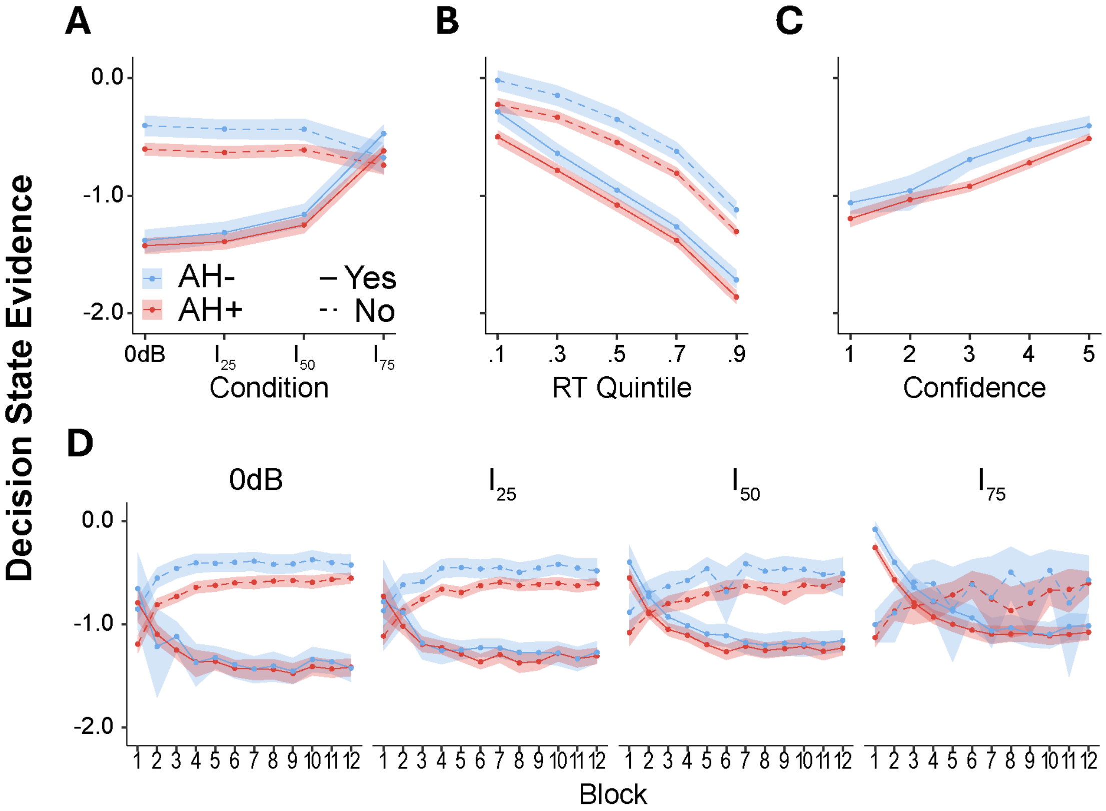


**Figure S7.** Decision-state evidence for the chosen response as a function of **A.** stimulus intensity and response; **B.** response-time quintile, **C.** confidence rating, and **D.** block, intensity, and response, each by group. (Means ± 95% bootstrap confidence intervals.)

### Second-stage thresholds and parameter recovery

Confidence thresholds were estimated from data pooled across participants, with the lowest threshold fixed at zero for identifiability, and were then held fixed when estimating participant-level coefficients. The estimated thresholds were approximately evenly spaced on the latent scale (0, 0.66, 1.50, 2.20), indicating that adjacent confidence levels were similarly distinct.

To assess recovery, we simulated confidence ratings from each participant's estimated second-stage coefficients, given their decision-state evidence, and refit the model. All coefficients were well recovered ($r > .89$). This analysis was conditioned on fitted first-stage estimates, so it did not address first-stage estimation error, which we examine in the following section.

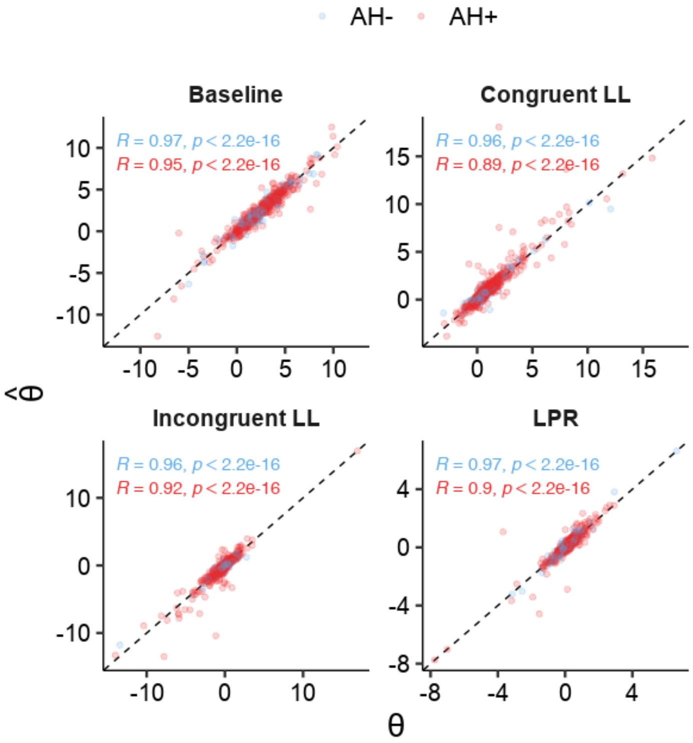


**Figure S8.** Recovered against generating values for each second-stage coefficient, by group. Dashed lines show identity.

### First-stage estimation error does not produce spurious second-stage group differences

Second-stage inputs were derived from estimates of participants’ first-stage parameters, not their true values. If error in these estimates differed between groups, it could distort each group's decision-state evidence differently, and the second-stage model could plausibly mistake this distortion for a group difference in metacognition. To test this, we simulated data in which the groups differed at the first stage but not the second, such that any second-stage group difference recovered from them could only arise from first-stage estimation error. Choices and response times were simulated from each participant's own first-stage parameters, and confidence was generated from the resulting decision-state evidence using second-stage coefficients shared across participants (sample medians of the fitted values). These data were then passed through our full fitting procedure: first-stage parameters were re-estimated from the simulated choices and response times, decision-state evidence was recomputed from these estimates, pooled thresholds were re-estimated, and second-stage coefficients were fit for each participant.

No coefficient differed between groups (all uncorrected $p \geq .099$; Bonferroni-corrected $p \geq .395$). The largest differences, in the weights on evidence for the choice and for the alternative, were small and opposite in direction to the observed group effects (choice: $\Delta_{\text{AH+–AH-}} = –0.033$, $W = 48,176$, $p = .112$; alternative: $\Delta_{\text{AH+–AH-}} = 0.027$, $W = 40,989$, $p = .099$). First-stage estimation error is therefore unlikely to account for the second-stage group differences reported in the main text.

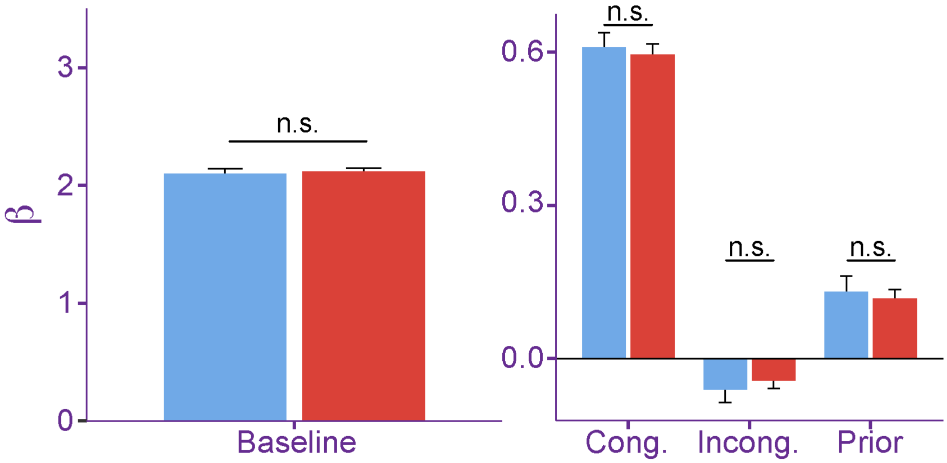


**Figure S9.** Second-stage group effects in data simulated without second-stage group differences. The data were simulated with second-stage coefficients identical for all participants, and first-stage parameters were re-estimated from the simulated choices and response times before the second stage was fit. The absence of group differences suggests that the second-stage group effects reported in the main text are unlikely to have arisen from first-stage estimation error. (Means ± 95% bootstrap confidence intervals.)

### First-stage clinical correlations

**Table S2: First-stage Spearman’s correlations**

| | Hallucinations (CHAT) | Delusion Presence (PDI) | Delusion Conviction (PDI) | Delusion Pervasiveness (PDI) | Delusion Distress (PDI) |
|---|---|---|---|---|---|
| Drift 0dB | 0.177*** | 0.157*** | 0.083 | 0.110* | 0.051 |
| Drift I25 | 0.128** | 0.165*** | 0.071 | 0.115* | 0.075 |
| Drift I50 | -0.064 | 0.027 | -0.005 | 0.043 | 0.047 |
| Drift I75 | -0.140** | -0.036 | -0.031 | -0.057 | -0.035 |
| Drift Prior | 0.028 | 0.004 | 0.000 | 0.041 | 0.015 |
| logit(bias) Baseline | -0.02 | -0.039 | -0.004 | -0.05 | -0.059 |
| logit(bias) Prior | -0.029 | 0.011 | -0.003 | -0.005 | 0.008 |
| Boundary | 0.017 | -0.006 | 0.033 | -0.054 | -0.043 |
| NDT | -0.105* | -0.019 | -0.066 | -0.046 | -0.013 |

* $p < .05$, ** $p < .01$, *** $p < .001$, ~ $p < .10$.

**Table S3: First-stage semi-partial Spearman’s correlations**

| | Hallucinations (CHAT) | Delusion Presence (PDI) | Delusion Conviction (PDI) | Delusion Pervasiveness (PDI) | Delusion Distress (PDI) |
|---|---|---|---|---|---|
| Drift 0dB | 0.103* | 0.082 | -0.027 | 0.045 | -0.087 |
| Drift I25 | 0.035 | 0.108* | -0.027 | 0.039 | -0.059 |
| Drift I50 | -0.107* | 0.039 | -0.007 | 0.031 | 0.02 |
| Drift I75 | -0.146*** | 0.054 | 0.024 | -0.026 | 0.013 |
| Drift Prior | 0.028 | -0.027 | -0.026 | 0.052 | -0.02 |
| logit(bias) Baseline | 0.007 | -0.006 | 0.018 | -0.017 | -0.026 |
| logit(bias) Prior | -0.044 | 0.029 | 0.006 | -0.014 | 0.012 |
| Boundary | 0.028 | 0.013 | 0.055 | -0.068 | -0.003 |
| NDT | -0.105* | 0.057 | -0.03 | -0.022 | 0.018 |

* $p < .05$, ** $p < .01$, *** $p < .001$, ~ $p < .10$.

### Second-stage clinical correlations

**Table S4: Second-stage Spearman’s correlations**

| | Hallucinations (CHAT) | Delusion Presence (PDI) | Delusion Conviction (PDI) | Delusion Pervasiveness (PDI) | Delusion Distress (PDI) |
|---|---|---|---|---|---|
| Baseline | 0.084 | 0.064 | 0.207*** | 0.072 | 0.000 |
| Congruent | 0.105* | 0.043 | 0.134** | 0.057 | -0.009 |
| Incongruent | -0.084 | -0.021 | -0.086 | -0.021 | 0.015 |
| Prior | 0.122** | 0.123** | 0.100* | 0.088 | 0.104* |

* $p < .05$, ** $p < .01$, *** $p < .001$, ~ $p < .10$.

**Table S5: Second-stage semi-partial Spearman’s correlations**

| | Hallucinations (CHAT) | Delusion Presence (PDI) | Delusion Conviction (PDI) | Delusion Pervasiveness (PDI) | Delusion Distress (PDI) |
|---|---|---|---|---|---|
| Baseline | 0.017 | -0.005 | 0.175*** | 0.01 | -0.048 |
| Congruent | 0.076 | -0.025 | 0.092~ | 0.026 | -0.057 |
| Incongruent | -0.077 | 0.025 | -0.064 | 0.003 | 0.032 |
| Prior | 0.049 | 0.032 | 0.048 | -0.034 | 0.043 |

* $p < .05$, ** $p < .01$, *** $p < .001$, ~ $p < .10$.
